# Higher-order statistics enable the perceptual separation of concurrent sound textures

**DOI:** 10.64898/2026.12.07.772067

**Authors:** Jarrod M. Hicks, Josh H. McDermott

## Abstract

The perceptual separation of concurrent sound sources (“streaming”) has been extensively studied with simple synthetic stimuli composed of tones and other discrete elements, but rarely with realistic environmental sounds. Many environmental sounds are “textures” (superpositions of similar events, as in rain or fire) and are defined by stationary statistical properties. Such sounds lack the discrete sound elements of simple synthetic stimuli, leaving it unclear whether and how concurrent textures could be perceptually separated. We measured whether human listeners could perceive concurrent textures as distinct sources. Listeners could distinguish scenes containing one versus two textures, but this ability depended on the textures’ higher-order statistical properties: performance was at chance for mixtures of noises that were spectrally matched to natural textures and improved as higher-order statistics were added using texture synthesis. The likelihood of perceiving two sources increased with stimulus duration, as in classical streaming “build up”. The results indicate that humans have internalized statistical regularities of natural textures and use this knowledge to analyze auditory scenes.

## Introduction

Consider the auditory experience of a walk in the woods. Sound might be concurrently produced by the rustling of leaves, the chirping of birds, and the flow of water in a nearby creek. These sounds have distinct sources in the world and are typically distinguishable as such to a human listener. However, the sounds produced by each source combine in the air, such that a single acoustic signal reaches a listener’s ears. Distinguishing the individual sound sources within a mixture is an ill-posed inference problem, often referred to as auditory scene analysis^1^.

Research on auditory scene analysis has historically been motivated by considerations of speech and music while being constrained by the stimuli that could be readily controlled and manipulated. Classical work mostly explored auditory scene analysis using simple stimuli, such as tones and noise bursts, that could be created using the signal generating tools of the era^2–15^, revealing many of the phenomena that now populate textbooks. For instance, sequences of simple stimulus elements can be heard to group into distinct perceptual “streams”, a process known as auditory streaming^16^. This process is typically thought to reflect inferences about the sound sources likely to have generated the stimulus sequence. Studies of streaming suggest that sound elements are more likely to be perceptually grouped into a common stream when they are similar in frequency or other dimensions^17^, akin to the Gestalt principle of grouping by similarity. Because the stimuli in these experiments consist of discrete events, it has been natural to frame scene analysis as a process of grouping individually perceived elements into streams.

Some everyday scenarios may be amenable to the view suggested by classical work, such as aspects of musical listening, in which sequences of notes bear some similarity to classical streaming stimuli^18,19^. However, many real-world sounds are not easily described in terms of discrete elements. For example, environmental sounds known as “textures” (e.g., rain, applause, chirping birds^20,21^) result from a superposition of many similar events. Such sounds often give rise to a unified percept characterized by aggregate statistical properties^21–27^ rather than discrete elements. It is thus unclear how the grouping principles proposed for classical stimuli relate to what happens when we listen to auditory scenes composed of such sounds.

In this paper, we use auditory textures to examine auditory scene analysis. Textures are an appealing genre of sounds with which to study scene analysis. First, they are ubiquitous in the world, comprising many of the sounds we hear on a daily basis. Second, they are arguably the only class of natural sounds for which perceptual representations are reasonably well captured by signal-computable models that support both analysis and synthesis^21,28^, thus permitting the controlled manipulation of natural sounds. Third, textures are rich and varied, containing higher-order statistical structure that is absent from the tones and noises used in classical work on auditory scene analysis.

Textures are distinguished from other natural sounds by stationarity. In naturally occurring textures, the superposition of many similar events (e.g., raindrops, hand claps, bird calls) tends to produce sounds whose properties are relatively stable over time and can be summarized by time-averaged statistics^21^. Most prior research on textures has characterized the perception of individual textures in terms of such statistics^21–27,29,30^. A few studies have measured how the perception of a texture is influenced by interrupting sounds, finding that the estimation of a texture’s statistics tends to exclude such sounds^25^, that textures are perceptually filled in during interrupting sounds that mask the texture^31^, and that the estimation of a texture’s statistical properties aids the detection of concurrent sounds^32^. However, it remains unclear what is perceived by humans when multiple textures are heard simultaneously.

We conducted a set of experiments to assess the perception of natural auditory scenes composed of concurrent sound textures, testing whether human listeners could recognize the presence of multiple textures and characterizing the conditions that enable this ability. A priori, it was not clear what to expect. Textures differ in many ways from the sounds used in previous studies of streaming, and it was not clear what regularities of textures might allow a listener to infer the presence of multiple sources from a texture mixture. However, it seemed possible that a lifetime of exposure to the statistics of the auditory world might leave human listeners with implicit knowledge of how the statistical properties of individual texture sources combine to yield those of an auditory scene, enabling accurate inferences of the underlying sources.

## General Experimental Procedures

### Sound texture sources

We used two sets of sound texture sources for our experiments. Experiments 1 and 7 used a set of 90 high-quality sound texture recordings used in previous work^21,22,25,31^ (see Table 1). For Experiments 2-6 and 8, we used a slightly larger set of high-quality sound texture recordings (see Table 2) comprised of the 120 textures with the highest realism ratings out of a set of 168 textures used in an experiment by McDermott and Simoncelli^21^ (after being synthesized using the McDermott and Simoncelli sound texture model; Experiment 4 of the original paper^21^). We chose this set to ensure that these textures would synthesize well and sound realistic. These textures had also been selected to resemble a single source, in the sense of having a homogeneous cause in the world (e.g., rain, wind, running water, fire, insects). They included nature sounds as well as sounds made by humans (e.g., applause, brushing teeth) and machines (e.g., helicopter, jackhammer).

**Table 1.** Sound texture sources used in Experiments 1 and 7. Repeated labels denote different recordings.

| **No.** | **Label** | **No.** | **Label** | **No.** | **Label** |
|---|---|---|---|---|---|
| 1 | Another cattle drive | 31 | Electric weed whacker | 61 | Animated crowd in a large hall |
| 2 | Bees | 32 | Steam railroad | 62 | Applause - big |
| 3 | Ducks feeding | 33 | Frying bacon | 63 | Applause - finale |
| 4 | Frogs | 34 | Frying eggs | 64 | Applause - no foreground |
| 5 | Frogs | 35 | Helicopter fly by | 65 | Crowd - interior theatre |
| 6 | Geese cackling | 36 | Horse pulling wagon | 66 | Crowd |
| 7 | Insects | 37 | IBM electric typewriter | 67 | Enthusiastic applause |
| 8 | Rattlesnake | 38 | Idling boat | 68 | Gargling |
| 9 | Blizzard | 39 | Jackhammers | 69 | Bath being drawn |
| 10 | Camp fire | 40 | Manipulating keys | 70 | Bubbling water |
| 11 | Fire - burning room | 41 | Modulated radio static | 71 | Fast running river |
| 12 | Fire - forest inferno | 42 | Motorbike | 72 | Gentle sea on beach |
| 13 | Heavy rain on hard surface | 43 | Newspaper printing press | 73 | Ocean waves |
| 14 | Heavy rain | 44 | Ox cart | 74 | Rain beating against window panes |
| 15 | Intersection | 45 | Pneumatic drills at road works | 75 | Rain dripping |
| 16 | Jungle rain | 46 | Pouring coffee beans | 76 | Rain in the woods |
| 17 | Very rough sea | 47 | Pouring coins | 77 | Rain metal |
| 18 | Wind moaning | 48 | Presses | 78 | River close |
| 19 | Wind sand | 49 | Radio static | 79 | River running over shallows |
| 20 | Wind whistling | 50 | Scratching beard | 80 | River slow |
| 21 | AC unit | 51 | Sewing machine | 81 | River small |
| 22 | AM radio noise | 52 | Shaking closets earthquake | 82 | River waterfall |
| 23 | Blender | 53 | Shaking paper | 83 | Seaside waves |
| 24 | Brushing teeth | 54 | Ship anchor up | 84 | Stream little waterfall |
| 25 | Electric saw | 55 | Steam engine | 85 | Stream near small waterfall |
| 26 | Crumpling paper | 56 | Steam train fast | 86 | Water dribbling |
| 27 | Crunching cellophane | 57 | Steam train slow | 87 | Water gurgling |
| 28 | Edger | 58 | Teletype | 88 | Water in sink |
| 29 | Electric adding machine | 59 | Train freight | 89 | Water trickling into pool |
| 30 | Electric drill | 60 | Wood shake | 90 | Waterfall |

**Table 2.** Sound texture sources used in Experiments 2–6 and 8. Repeated labels denote different recordings.

| **No.** | **Label** | **No.** | **Label** | **No.** | **Label** |
|---|---|---|---|---|---|
| 1 | Bubbling water | 41 | Tire rolling on gravel | 81 | Wind - whistling |
| 2 | Heavy rain on hard surface | 42 | Horse and buggy | 82 | Wind - moaning |
| 3 | Rain | 43 | Ox cart | 83 | Wind - spooky |
| 4 | Jungle rain | 44 | Fire - forest inferno | 84 | Radio static |
| 5 | Heavy rain falling and dripping | 45 | Fire - burning room | 85 | Radio static |
| 6 | Rain in woods | 46 | Fire - burning room | 86 | Radio static |
| 7 | Rain in woods | 47 | Fire | 87 | Air conditioner |
| 8 | River running over shallows | 48 | Fire | 88 | Blender |
| 9 | Small river | 49 | Fire | 89 | Vacuum cleaner |
| 10 | Fast running river | 50 | Fire - in chimney | 90 | Sanding by hand |
| 11 | Stream | 51 | Insects in swamp | 91 | Scratching beard |
| 12 | Stream near small waterfall | 52 | Frogs | 92 | Rubbing cloth |
| 13 | Thunder and rain | 53 | Frogs | 93 | Frying eggs |
| 14 | Water trickling into pool | 54 | Frogs and insects | 94 | Frying bacon |
| 15 | Bathroom sink | 55 | Frogs | 95 | Babble |
| 16 | Water running into sink | 56 | Insects during day in South | 96 | Crowd noise |
| 17 | Bath being drawn | 57 | Frogs | 97 | Bee swarm |
| 18 | Waterfall | 58 | Shaking coins | 98 | Bee swarm |
| 19 | Cement mixer | 59 | Rolling coin | 99 | Brushing teeth |
| 20 | Construction site ambience | 60 | Pouring coins | 100 | Cat lapping milk |
| 21 | Bulldozer | 61 | Jingling keys | 101 | Chickens squawking |
| 22 | Steam shovel | 62 | Pouring coins | 102 | Rattlesnake rattle |
| 23 | Industrial machinery | 63 | Applause - big room | 103 | Writing with pen on paper |
| 24 | Pneumatic drills | 64 | Applause - large crowd | 104 | Water lapping gently |
| 25 | Jackhammer | 65 | Applause | 105 | Lapping waves |
| 26 | Metal lathe | 66 | Applause | 106 | Lake shore |
| 27 | Power saw | 67 | Rhythmic applause | 107 | Surf hitting beach |
| 28 | Power saw | 68 | Drumroll | 108 | Seaside waves |
| 29 | Sander | 69 | Cymbals shaking | 109 | Battle explosions |
| 30 | Sparrows - large excited group | 70 | Tambourine shaking | 110 | Idling boat |
| 31 | Birds in forest | 71 | Castanets | 111 | Motorcycle idling |
| 32 | Seagulls | 72 | Steam train | 112 | WWII bomber plane |
| 33 | Pigeons cooing | 73 | Diesel train | 113 | Electric adding machine |
| 34 | Geese cackling | 74 | Train locomotive - steam engine | 114 | Linotype |
| 35 | Birds in tropical forest | 75 | Steam engine | 115 | Printing press |
| 36 | Ducks quacking | 76 | Rustling paper | 116 | Teletype - city room |
| 37 | Horse trotting on cobblestones | 77 | Crunching cellophane | 117 | Teletype |
| 38 | Horse walking in snow | 78 | Crumpling paper | 118 | Helicopter |
| 39 | Horse pulling wagon | 79 | Rustling paper | 119 | Helicopter fly by |
| 40 | Horse and carriage | 80 | Wind - blowing | 120 | Ship anchor being raised |

### Experimental procedure for online participants

This section is replicated with minor changes from a previous publication from our lab^32^. We conducted our experiments online using the Amazon Mechanical Turk and Prolific crowdsourcing platforms. Experiments 1 and 7 were conducted in 2022 on Amazon Mechanical Turk. Experiments 2-6 and 8 were conducted in 2024-2026 on Prolific. Across multiple studies from our laboratory, we have found that online data can be of comparable quality to data collected in the lab provided a few modest steps are taken to standardize sound presentation, encourage compliance and promote task engagement^31,33–38^.

Participants were asked to perform the experiment in a quiet location and minimize external sounds as much as possible. Next, participants were instructed to set the computer volume to a comfortable level while listening to a calibration noise signal whose root-mean-square (RMS) amplitude was set to the maximum sound amplitude presented during the main experimental task. Each experiment then began with a “headphone check” task to help ensure participants were wearing headphones^39^. Ensuring headphone use provides more standardized sound presentation across participants and helps to improve overall listening conditions by reducing external background noise. Following the headphone check task, each participant performed a set of practice trials for which feedback was provided after each response. The practice trials helped to ensure participants understood the task instructions, could perform the task correctly and were familiar with all experimental conditions.

All participants provided informed consent and the Massachusetts Institute of Technology Committee on the Use of Humans as Experimental Subjects (COUHES) approved all experiments. Amazon Mechanical Turk participants were required to be in the United States, to have a HIT approval rate of greater than 95%, and to have had more than 100 HITs approved. Prolific participants were required to be in Canada, the United Kingdom, or the United States, to have an approval rate of greater than 95%, and to be fluent in English. In total, we analyzed data from 769 participants.

### Sample sizes

Sample sizes were chosen based on the goal of each experiment. Experiments 1, 7, and 8 required reliable measurements of responses to individual stimuli, so we collected data until split-half reliability was high: 0.94 for one-source scenes and 0.96 for two-source scenes in Experiment 1, 0.97 for Experiment 7, and 0.92 for two-source scenes in Experiment 8. The remaining experiments tested mean effects across conditions and did not require resolving individual stimulus judgments, so we collected smaller samples. Experiments 2, 3, and 5 had 60 trials per condition and approximately 25–30 participants each. Because Experiments 4 and 6 distributed 60 trials across six conditions (10 trials per condition), we substantially increased the sample size to approximately 100 participants to compensate for the reduced data per condition. Obtaining an exact target sample size was difficult because we collected data online in batches and screened participants to ensure data quality (e.g., removing participants who failed a headphone check). As a result, the final number of participants in each experiment sometimes differed somewhat from what we intended. The sample size for each experiment is reported in its Methods section.

### Experiment 1: Human listeners can stream concurrent sound textures

We began by asking whether humans tend to perceive a mixture of two concurrent sound textures as originating from distinct sources, analogous to classical judgments of “streaming”^3,40^. Here and in other experiments in this paper, mixtures were composed of texture sources that began and ended synchronously, to avoid onset differences that would otherwise provide a cue to the presence of multiple sources. We selected a set of textures that were identifiable^21^ and that we considered to resemble a single source, in the sense of having a homogeneous cause in the world (e.g., rain, wind, running water, fire, insects). Participants heard auditory scenes composed of either a single texture (one-source scene) or a mixture of two textures (two-source scene, created by summing the waveforms of the two textures) and reported whether they perceived one or two sources (Fig. 1A). All scenes (both one- and two-source) were RMS-normalized to the same level to prevent overall level from providing a cue to the number of sources.

**Figure 1.**
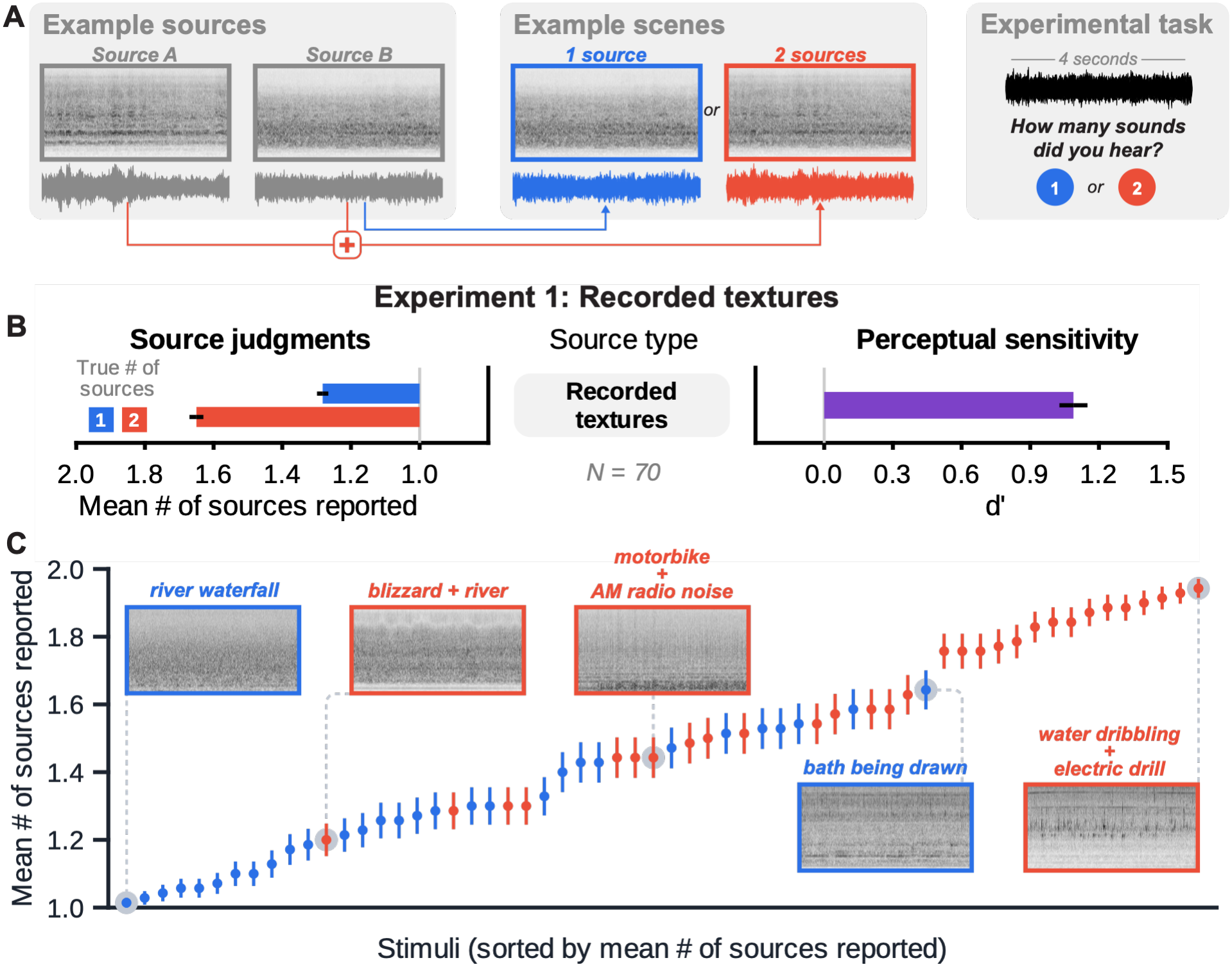
Experiment 1: Detection of concurrent textures. **A.** Experimental task. Listeners heard a sound signal that was either an excerpt of a single source texture or a mixture of two source textures and judged whether the sound contained one or two sources. **B**. Results of Experiment 1 (recorded texture sources). Left panel: mean number of sources reported for sound generated from one and two texture sources. Right panel: sensitivity to presence of two sources. Here and elsewhere, error bars plot SEM. **C**. Results of Experiment 1 for individual stimuli. Each dot corresponds to a single stimulus. Arrangement on x-axis is in order of the mean number of sources reported for the stimulus, which is plotted on the y-axis. Inset panels display cochleagrams (time-frequency representation approximating the representation produced by the ear) for example stimuli.

#### Experiment 1 Methods

##### Stimuli

We used a set of 90 4-second-long texture excerpts sampled from longer recorded textures (see Table 1). We randomly paired 60 of these texture sources (see Table 3) and created a set of 30 two-source scenes by normalizing the sources to have the same RMS level then summing their waveforms. The remaining 30 texture sources were presented in isolation (one-source scenes), normalized to the same RMS level as the two-source scenes to prevent sound level from being used as a cue to judge the number of sources. Every participant heard the same set of 30 one-source and 30 two-source scenes. To screen out participants who may have been randomly guessing, we also included 20 “catch” trials. These catch trials included five trials with isolated texture excerpts, five trials with isolated speech excerpts, five trials with mixtures of two texture excerpts, and five trials with mixtures of one texture excerpt and one speech excerpt. We chose the sources and pairings for the catch trials such that the correct answer for these trials would be relatively obvious—we expected every attentive and normal-hearing participant to achieve at least 75% on the catch trials, provided they understood the instructions.

**Table 3.** Source pairings for Experiments 1 and 7. Each row is one pair; Source A and Source B are the two sources in that pair, numbered as in Table 1.

| **Pair** | **Source A** | **Source B** | **Pair** | **Source A** | **Source B** | **Pair** | **Source A** | **Source B** |
|---|---|---|---|---|---|---|---|---|
| 1 | 27 | 52 | 11 | 64 | 34 | 21 | 55 | 28 |
| 2 | 8 | 40 | 12 | 84 | 46 | 22 | 12 | 35 |
| 3 | 74 | 62 | 13 | 10 | 43 | 23 | 11 | 89 |
| 4 | 16 | 77 | 14 | 85 | 39 | 24 | 48 | 58 |
| 5 | 7 | 14 | 15 | 63 | 87 | 25 | 76 | 59 |
| 6 | 68 | 80 | 16 | 78 | 75 | 26 | 61 | 2 |
| 7 | 37 | 72 | 17 | 9 | 79 | 27 | 71 | 18 |
| 8 | 67 | 90 | 18 | 88 | 81 | 28 | 42 | 22 |
| 9 | 50 | 57 | 19 | 70 | 3 | 29 | 86 | 30 |
| 10 | 45 | 13 | 20 | 4 | 1 | 30 | 15 | 47 |

##### Procedure

The experiment consisted of 80 trials (60 experimental trials and 20 catch trials) presented in a random order for each participant. On half of these trials, participants heard a sound generated from one source, and on the other half of these trials, participants heard a sound generated from two sources. Participants heard each trial once and judged the number of sources (one or two).

##### Participants

A total of 150 participants were recruited through Amazon Mechanical Turk. Of these, 77 participants were excluded either because they failed the headphone check task, had self-reported hearing loss, withdrew from the experiment, or completed less than 90% of experimental trials. Finally, 3 participants were excluded due to low performance on catch trials (< 75% correct). This resulted in a total of 70 participants included in data analyses. Of these participants, 29 identified as female, 36 as male, and 1 as nonbinary (4 participants did not provide a response). The average age of participants was 35.9 (s.d. = 8.9). All participants were unique to this experiment.

##### Statistics and data analysis

For each participant, we computed the mean number of sources reported for scenes generated from one source and for scenes generated from two sources, then compared these with a paired-samples t-test and reported the t-statistic, p-value and Cohen’s d (specifically, the unbiased estimate also known as Hedges’ g^41^).

To quantify sensitivity, we analyzed the streaming judgments within a signal detection framework in which participants detect the presence of a second source. We computed hit rates (proportion of trials participants judged there to be two sources when the stimulus was generated from two sources) and false alarm rates (proportion of trials participants judged there to be two sources when the stimulus was generated from one source). We note that the hit and false alarm rates can be obtained from the mean number of sources reported, minus one. We then computed participants’ perceptual sensitivity as d’: *d*^′^ = Φ^−1^(Hit Rate) − Φ^−1^(False Alarm Rate) where Φ^−1^ is the inverse CDF of the standard normal distribution. We assumed data were normally distributed and evaluated this by eye. We performed a one-sample t-test to test whether sensitivity was above chance and reported the t-statistic, p-value and Cohen’s d.

Split-half reliability of the mean judgments per stimulus was computed by randomly splitting the sample of participants in half, measuring the Pearson correlation between mean judgments in each half, and then applying the Spearman-Brown correction. We measured and reported the split-half reliability separately for one-source and two-source scenes. Additionally, since the estimated reliability depends on the specific random split of participants, we repeated this procedure for 10,000 random splits. Because the resulting distribution of reliabilities was skewed, we applied the Fisher z-transform to make the distribution approximately normal. We then took the mean of the Fisher z-transformed distribution (i.e., mean across all random splits) and applied the inverse Fisher z-transformation to obtain our final measure of split-half reliability. We reported, separately for one-source and two-source scenes, the mean split half reliability and the empirical 95% confidence interval surrounding the mean.

#### Experiment 1 Results

Participants were overall more likely to judge scenes composed of two concurrent textures as containing two sources than they were for scenes composed of individual textures (Fig. 1B, t(69)=20.00, p<0.001, Cohen’s d=2.35). We quantified participants’ ability to detect the presence of multiple sources using d’ and found sensitivity to be significantly greater than chance (d’=1.09, t(69)=17.77, p<0.001, Cohen’s d=2.10). An analysis of the mean response for individual stimuli nonetheless revealed large, reliable differences across stimuli (Fig. 1C; split-half reliability of average response for one-source scenes: r=0.94, 95% CI: [0.90, 0.97]; split-half reliability of average response for two-source scenes: r=0.96, 95% CI: [0.93, 0.98]) in which some two-source scenes tended to be mistakenly judged as being a single source, and some one-source scenes tended to be mistakenly judged to be two sources. Thus, although listeners could reliably distinguish scenes containing one versus two textures overall, the large variation in judgments across stimuli suggests that the perceptual organization of a scene might depend on the statistical properties of the textures and their relationship to one another.

### Experiments 2-4: Texture streaming is dependent on higher-order statistics

To clarify the stimulus properties underlying the perception of multiple concurrent textures, we conducted a series of follow-up experiments in which we expanded the stimulus set to 120 source textures and 300 unique texture mixtures, allowing us to characterize texture streaming across a larger and more diverse set of scenes.

### Experiment 2: Texture streaming does not occur with spectrally matched noises

In Experiment 2, we tested whether the frequency spectrum alone could account for streaming judgments. For each recorded texture (Fig. 2A), we synthesized a corresponding spectrally matched noise (Fig. 2B). Participants performed the same streaming task from Experiment 1, with half of the trials created using the recorded textures and half using their spectrally matched noise counterparts. Each trial contained only textures or only noises, never a mixture of the two.

**Figure 2.**
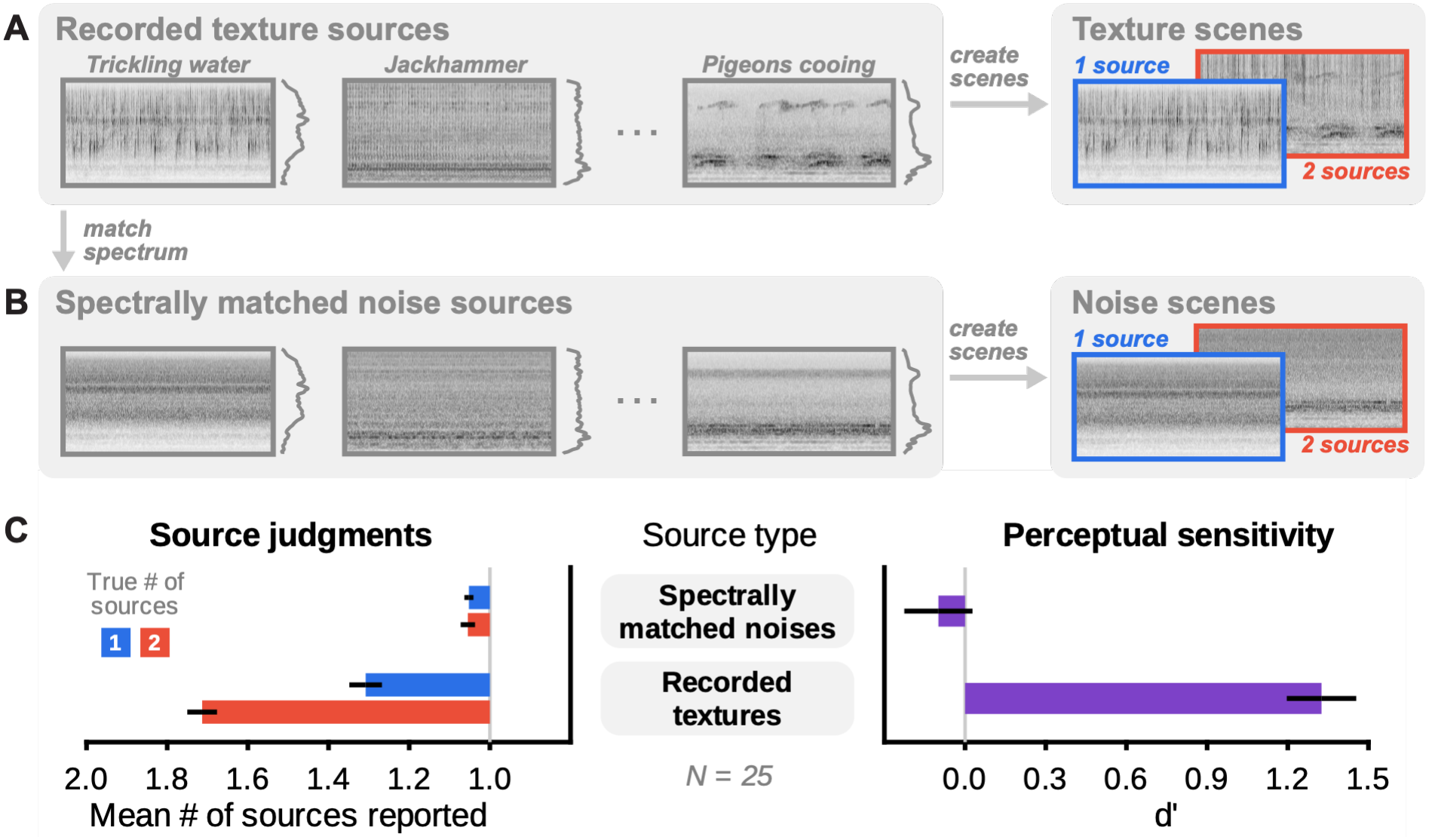
Experiment 2: Detection of concurrent textures and spectrally matched noises. **A**. Example recorded texture sources used to create scenes consisting of one or two sources. Panels display cochleagrams (time-frequency representation approximating the representation produced by the ear) and mean excitation patterns for example texture sources. Excitation patterns were computed as the average power in each cochlear channel (the time average of the squared envelope) raised to the same compressive exponent used for the cochleagram. **B**. Example spectrally matched noise sources used to create scenes consisting of one or two sources. Each noise source was created by measuring the spectrum of a recorded texture source and imposing this spectrum onto noise. **C**. Results of Experiment 2 (recorded texture sources and spectrally matched noises). Left panel: mean number of sources reported for sound generated from one and two sources. Right panel: sensitivity to presence of two sources. Here and elsewhere, error bars plot SEM.

#### Experiment 2 Methods

##### Source pairings

We used a set of 120 4-second-long texture excerpts sampled from longer recorded textures (see Table 2). We increased the number of textures relative to that used in Experiment 1 because this experiment included more conditions. We created a set of 60 texture source pairings by randomly pairing each of the 120 texture sources, then repeated this process five times to generate five sets of texture source pairings, each with unique pairings, for a total of 300 unique texture source pairings (see Table 4). Pairings were used to organize the assignment of sources to scenes. A two-source scene was the superposition of both members of a pair. The corresponding one-source scene consisted of whichever member of the pair had statistics closer to those of the two-source scene, as measured by the texture distance (defined in the section “Sound texture distance metric” below). Because each source belonged to exactly one pairing within a set, building every scene from a distinct pairing ensured that no source was presented more than once within an experimental session. These source pairings were used in Experiments 2-6 and 8.

**Table 4.** Source pairings for Experiments 2–6 and 8. A and B are the two sources in each pair, numbered as in Table 2. Each block of three columns is one pairing set of 60 pairs (1–60, 61– 120, etc.) that uses all 120 sources exactly once.

| **Pair** | **A** | **B** | **Pair** | **A** | **B** | **Pair** | **A** | **B** | **Pair** | **A** | **B** | **Pair** | **A** | **B** |
|---|---|---|---|---|---|---|---|---|---|---|---|---|---|---|
| 1 | 99 | 3 | 61 | 17 | 109 | 121 | 57 | 77 | 181 | 85 | 2 | 241 | 71 | 73 |
| 2 | 113 | 64 | 62 | 29 | 28 | 122 | 101 | 108 | 182 | 51 | 16 | 242 | 61 | 91 |
| 3 | 12 | 57 | 63 | 102 | 105 | 123 | 96 | 107 | 183 | 54 | 28 | 243 | 57 | 79 |
| 4 | 111 | 96 | 64 | 44 | 63 | 124 | 83 | 66 | 184 | 53 | 112 | 244 | 112 | 106 |
| 5 | 82 | 108 | 65 | 20 | 51 | 125 | 93 | 90 | 185 | 14 | 27 | 245 | 49 | 4 |
| 6 | 112 | 50 | 66 | 70 | 99 | 126 | 64 | 8 | 186 | 25 | 81 | 246 | 5 | 104 |
| 7 | 47 | 102 | 67 | 34 | 27 | 127 | 47 | 19 | 187 | 103 | 7 | 247 | 83 | 32 |
| 8 | 59 | 10 | 68 | 57 | 48 | 128 | 115 | 109 | 188 | 36 | 45 | 248 | 27 | 96 |
| 9 | 120 | 4 | 69 | 78 | 120 | 129 | 44 | 26 | 189 | 8 | 111 | 249 | 33 | 78 |
| 10 | 42 | 109 | 70 | 80 | 77 | 130 | 118 | 15 | 190 | 120 | 5 | 250 | 44 | 109 |
| 11 | 68 | 93 | 71 | 11 | 24 | 131 | 24 | 75 | 191 | 69 | 41 | 251 | 9 | 88 |
| 12 | 45 | 106 | 72 | 103 | 106 | 132 | 94 | 27 | 192 | 58 | 12 | 252 | 67 | 10 |
| 13 | 71 | 103 | 73 | 33 | 116 | 133 | 42 | 28 | 193 | 20 | 29 | 253 | 41 | 117 |
| 14 | 61 | 98 | 74 | 73 | 61 | 134 | 55 | 92 | 194 | 92 | 32 | 254 | 65 | 105 |
| 15 | 11 | 46 | 75 | 72 | 31 | 135 | 1 | 79 | 195 | 55 | 113 | 255 | 7 | 118 |
| 16 | 81 | 31 | 76 | 15 | 74 | 136 | 3 | 113 | 196 | 75 | 119 | 256 | 94 | 114 |
| 17 | 7 | 63 | 77 | 58 | 69 | 137 | 5 | 25 | 197 | 87 | 106 | 257 | 97 | 99 |
| 18 | 84 | 23 | 78 | 49 | 85 | 138 | 46 | 29 | 198 | 105 | 48 | 258 | 51 | 70 |
| 19 | 5 | 114 | 79 | 9 | 79 | 139 | 102 | 82 | 199 | 83 | 110 | 259 | 47 | 120 |
| 20 | 40 | 53 | 80 | 94 | 10 | 140 | 106 | 10 | 200 | 73 | 86 | 260 | 102 | 25 |
| 21 | 21 | 36 | 81 | 13 | 43 | 141 | 41 | 59 | 201 | 74 | 6 | 261 | 8 | 34 |
| 22 | 60 | 118 | 82 | 8 | 59 | 142 | 70 | 61 | 202 | 78 | 98 | 262 | 58 | 21 |
| 23 | 69 | 28 | 83 | 96 | 97 | 143 | 87 | 103 | 203 | 108 | 61 | 263 | 13 | 23 |
| 24 | 9 | 95 | 84 | 107 | 82 | 144 | 91 | 89 | 204 | 38 | 4 | 264 | 56 | 100 |
| 25 | 27 | 35 | 85 | 64 | 89 | 145 | 60 | 114 | 205 | 97 | 46 | 265 | 68 | 76 |
| 26 | 119 | 86 | 86 | 108 | 75 | 146 | 16 | 119 | 206 | 118 | 70 | 266 | 18 | 6 |
| 27 | 75 | 17 | 87 | 5 | 71 | 147 | 62 | 105 | 207 | 33 | 13 | 267 | 113 | 92 |
| 28 | 24 | 77 | 88 | 119 | 26 | 148 | 18 | 71 | 208 | 37 | 42 | 268 | 52 | 90 |
| 29 | 107 | 74 | 89 | 53 | 36 | 149 | 52 | 13 | 209 | 9 | 99 | 269 | 80 | 36 |
| 30 | 33 | 48 | 90 | 19 | 55 | 150 | 49 | 53 | 210 | 109 | 23 | 270 | 38 | 17 |
| 31 | 2 | 32 | 91 | 98 | 87 | 151 | 7 | 9 | 211 | 30 | 96 | 271 | 74 | 22 |
| 32 | 72 | 44 | 92 | 23 | 104 | 152 | 43 | 110 | 212 | 35 | 60 | 272 | 62 | 116 |
| 33 | 65 | 104 | 93 | 1 | 56 | 153 | 6 | 35 | 213 | 114 | 116 | 273 | 82 | 103 |
| 34 | 87 | 41 | 94 | 21 | 16 | 154 | 37 | 23 | 214 | 101 | 64 | 274 | 89 | 24 |
| 35 | 43 | 22 | 95 | 41 | 113 | 155 | 21 | 45 | 215 | 104 | 91 | 275 | 53 | 29 |
| 36 | 88 | 117 | 96 | 112 | 32 | 156 | 100 | 51 | 216 | 3 | 100 | 276 | 40 | 77 |
| 37 | 15 | 37 | 97 | 40 | 118 | 157 | 38 | 97 | 217 | 10 | 66 | 277 | 11 | 84 |
| 38 | 67 | 100 | 98 | 117 | 37 | 158 | 17 | 74 | 218 | 72 | 19 | 278 | 15 | 85 |
| 39 | 51 | 79 | 99 | 86 | 60 | 159 | 69 | 54 | 219 | 76 | 117 | 279 | 20 | 110 |
| 40 | 6 | 19 | 100 | 18 | 91 | 160 | 11 | 12 | 220 | 18 | 50 | 280 | 19 | 37 |
| 41 | 16 | 20 | 101 | 83 | 38 | 161 | 81 | 50 | 221 | 59 | 11 | 281 | 1 | 2 |
| 42 | 115 | 54 | 102 | 65 | 25 | 162 | 72 | 34 | 222 | 115 | 34 | 282 | 55 | 30 |
| 43 | 116 | 85 | 103 | 22 | 35 | 163 | 98 | 116 | 223 | 49 | 71 | 283 | 46 | 87 |
| 44 | 13 | 49 | 104 | 45 | 46 | 164 | 58 | 76 | 224 | 93 | 1 | 284 | 101 | 48 |
| 45 | 83 | 62 | 105 | 110 | 4 | 165 | 78 | 39 | 225 | 89 | 15 | 285 | 95 | 35 |
| 46 | 38 | 18 | 106 | 14 | 50 | 166 | 73 | 4 | 226 | 62 | 31 | 286 | 59 | 108 |
| 47 | 29 | 110 | 107 | 47 | 6 | 167 | 86 | 30 | 227 | 94 | 77 | 287 | 26 | 42 |
| 48 | 30 | 34 | 108 | 2 | 93 | 168 | 85 | 20 | 228 | 52 | 56 | 288 | 54 | 93 |
| 49 | 58 | 52 | 109 | 111 | 66 | 169 | 99 | 117 | 229 | 21 | 80 | 289 | 14 | 28 |
| 50 | 90 | 56 | 110 | 7 | 12 | 170 | 40 | 22 | 230 | 90 | 107 | 290 | 60 | 69 |
| 51 | 55 | 94 | 111 | 30 | 42 | 171 | 95 | 67 | 231 | 79 | 63 | 291 | 107 | 115 |
| 52 | 91 | 39 | 112 | 100 | 101 | 172 | 88 | 80 | 232 | 40 | 95 | 292 | 16 | 66 |
| 53 | 73 | 8 | 113 | 92 | 90 | 173 | 31 | 112 | 233 | 88 | 44 | 293 | 64 | 81 |
| 54 | 70 | 105 | 114 | 95 | 39 | 174 | 111 | 120 | 234 | 39 | 68 | 294 | 63 | 39 |
| 55 | 76 | 101 | 115 | 3 | 62 | 175 | 33 | 2 | 235 | 47 | 65 | 295 | 75 | 86 |
| 56 | 25 | 26 | 116 | 76 | 84 | 176 | 56 | 68 | 236 | 67 | 17 | 296 | 43 | 98 |
| 57 | 66 | 80 | 117 | 115 | 67 | 177 | 48 | 63 | 237 | 57 | 26 | 297 | 50 | 119 |
| 58 | 14 | 92 | 118 | 88 | 52 | 178 | 84 | 36 | 238 | 84 | 43 | 298 | 45 | 72 |
| 59 | 89 | 1 | 119 | 54 | 114 | 179 | 14 | 65 | 239 | 102 | 24 | 299 | 31 | 3 |
| 60 | 78 | 97 | 120 | 68 | 81 | 180 | 32 | 104 | 240 | 22 | 82 | 300 | 111 | 12 |

##### Stimuli

We used the texture source pairings to generate texture mixtures by normalizing the sources to have the same RMS level then summing their waveforms. We additionally created stimuli in which we replaced each of the texture sources with spectrally matched noises by setting the Fourier amplitudes of a noise signal equal to the Fourier amplitudes of the corresponding sound texture and then performing the inverse Fourier transform. This yielded a total of 840 unique stimuli: 120 one-source texture scenes, 120 one-source spectrally matched noise scenes, 300 two-source texture scenes, and 300 two-source spectrally matched noise scenes. As in Experiment 1, all stimuli were normalized to the same RMS level to prevent sound level from being used as a cue to judge the number of sources. Finally, we also used the same 20 catch trial stimuli from Experiment 1.

##### Procedure

Each participant was randomly assigned one of the five sets of 60 source pairings. Every pairing contributed one scene (trial) to each stimulus type (recorded textures and spectrally matched noises), for a total of 120 experimental scenes. Within each stimulus type, half of the pairings were rendered as two-source scenes and half as one-source scenes. This assignment was reversed across stimulus types. In other words, for each participant, pairings rendered as two-source scenes for textures were rendered as one-source scenes for noises, and vice versa. Consequently, for a given stimulus type, no source appeared in more than one scene, and participants heard 30 scenes in each combination of stimulus type and number of sources. Which half of the pairings was rendered as two-source scenes for textures was counterbalanced across participants. In total, the experiment consisted of 140 trials: 30 one-source texture trials, 30 one-source spectrally matched noise trials, 30 two-source texture trials, and 30 two-source spectrally matched noise trials and 20 catch trials. Trials were presented in a random order for each participant. Participants heard each trial once and judged the number of sources (one or two).

##### Participants

A total of 50 participants were recruited through Prolific. Of these, 25 participants were excluded either because they failed the headphone check task, had self-reported hearing loss, withdrew from the experiment, or completed less than 90% of experimental trials. No participants were excluded due to low performance on catch trials (< 75% correct). This resulted in a total of 25 participants included in data analyses. Of these participants, 16 identified as female and 9 as male. The average age of participants was 35.9 (s.d. = 10.3). All participants were unique to this experiment.

##### Statistics and data analysis

We computed hit rates, false alarm rates, and d’ (as in Experiment 1) separately for texture and spectrally matched noise stimuli. We assumed data were normally distributed and evaluated this by eye. Within each stimulus type, we compared the mean number of sources reported for one-source and two-source scenes with paired-sample t-tests and tested whether d’ differed from zero with one-sample t-tests. We compared sensitivity between stimulus types with a paired-samples t-test. For each statistical test, we reported the t-statistic, p-value and Cohen’s d.

#### Experiment 2 Results

It seemed plausible *a priori* that the perception that a sound contained two sources could be driven by spectral differences between textures^3^, akin to classical effects with synthetic tones. Instead, the stimuli generated from such “noise textures” were almost always heard as a single source, regardless of whether one or two noises were present (Fig. 2C; mean response = 1.05 sources; no significant difference in responses for one and two sources: t(24)=0.23, p=0.82, Cohen’s d=0.03; sensitivity not significantly different from 0: d’ = -0.10, t(24)=-0.78, p=0.44, Cohen’s d=-0.15). By contrast, the results with recorded textures replicated those of Experiment 1 (significant difference in responses for one and two sources: t(24)=12.66, p<0.001, Cohen’s d=2.03; sensitivity significantly different from 0: d’ = 1.33, t(24)=10.26, p<0.001, Cohen’s d=1.99). Thus, differences in the frequency spectrum were insufficient to account for a percept of two sources.

### Experiment 3: Texture streaming is enabled by higher-order statistics

In Experiment 3, we asked whether higher-order statistical structure, which is thought to provide a basis for the perceptual representation of individual textures, could support the ability to distinguish multiple concurrent textures. We substituted textures synthesized from the McDermott and Simoncelli (M&S) texture model^21^ for recorded textures, matching the full set of statistics in the original model to those of each recorded texture used in Experiment 2 (Fig. 3A-C). Because the synthetic textures are constrained only by the measured statistics during sound synthesis, they isolate the role of these statistics. Prior work has shown that textures synthesized in this way tend to be recognizable^21^, though they are often not fully realistic.

**Figure 3.**
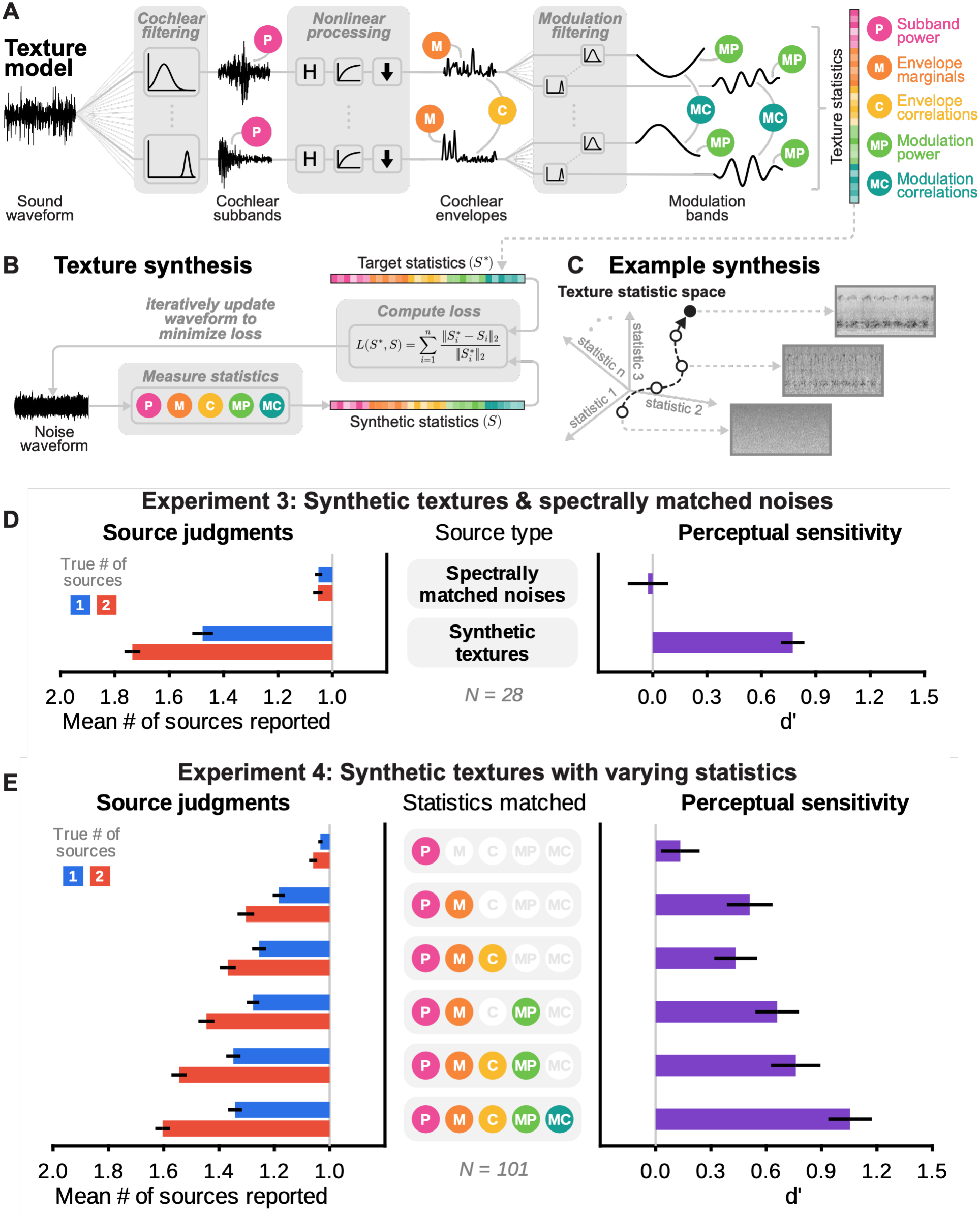
Experiments 3 and 4: Texture streaming depends on higher-order statistics. **A**. Sound texture model used for stimulus synthesis. Marginal statistics and correlations were measured from two stages of a standard model of the auditory periphery, encompassing bandpass filtering and modulation filtering. Here and elsewhere, letters denote classes of statistics: P, subband power; M, envelope marginal statistics (mean, variance, skew); C, cross-channel envelope correlations; MP, modulation power (capturing power in different rates of amplitude modulation); MC, modulation correlations (between different bands of modulations; these include both the C1 and C2 correlations from the McDermott and Simoncelli model). **B**. Sound texture synthesis procedure. A sound signal was iteratively adjusted until its statistics approached a set of target statistics measured from a recorded sound texture. **C**. Example synthesis trajectory illustrating convergence toward target statistics. Panels show cochleagrams of the initial random noise seed (bottom), the synthetic texture part way through synthesis (middle) and final synthesized texture (top). **D**. Results of Experiment 3 (discrimination of one vs. two concurrent sources, with either synthesized texture or spectrally matched noise sources). Left panel: mean number of sources reported for sound generated from one or two texture sources. Right panel: sensitivity to presence of two sources. Here and elsewhere, error bars plot SEM. **E**. Results of Experiment 4 (textures synthesized with varying classes of statistics matched). Same conventions as panel D.

### Sound texture model

We used a PyTorch implementation of the McDermott and Simoncelli sound texture model^21^. Due to computational limitations, the original model used 30 cochlear filters and measured only a subset of all possible envelope correlations and C1 modulation correlations. In the model used in this paper, we increased the number of cochlear filters to 50 and measured (and imposed) all envelope correlations and C1 modulation correlations, as we found this yielded more realistic textures in some cases. We additionally omitted the cochlear envelope kurtosis from the model as we found it did not have a large impact on synthesis. In total, our model measured 10,375 statistics from the following statistic classes: cochlear subband variance (i.e., cochlear subband power, denoted “P”), cochlear envelope marginals (collectively denoted “M”, consisting of mean, variance and skew), cochlear envelope correlations (denoted “C”), modulation power (denoted “MP”), and modulation correlations (collectively denoted “MC”, consisting of C1 correlations and C2 correlations).

### Sound texture synthesis

Synthetic texture stimuli were generated by iteratively updating the waveform of a random noise signal to match a set of target texture statistics. On each iteration, we measured the statistics of the synthetic signal and compared them to the target statistics by computing a normalized L2 norm for each class of statistics then summing across classes to obtain the final loss:

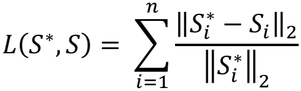

where *S*^∗^ is the set of target statistics, *S* is the set of synthetic statistics, *i* indexes the class of statistics for which the L2 norm was computed, and *n* is the total number of statistic classes. We performed gradient descent on the waveform using the gradient of the loss function *L*, iteratively updating the waveform to minimize the difference between the synthetic signal’s statistics and the target statistics. Optimization was carried out using the Adam optimizer^42^ with an initial learning rate of 0.5. We used a learning rate schedule in which the learning rate was halved every 125 gradient steps, and ran the synthesis for a total of 2,000 steps. As in previous studies, the synthesis process was considered to have converged when the average signal-to-noise ratio (SNR, calculated from the ratio of the magnitude of the target statistic to the magnitude of the difference between the target statistic and the value of the statistic for the synthetic signal) across all statistic classes reached 20 dB or higher^21^.

#### Experiment 3 Methods

##### Stimuli

Stimuli were identical to those of Experiment 2, apart from replacing the recorded textures used in Experiment 2 with synthesized textures. We created 8-second-long synthetic textures by synthesizing from statistics measured from the recorded textures used in Experiment 2. After synthesizing the textures, we created experimental stimuli in the same manner as Experiment 2 (i.e., using the same sets of source pairings) using the first four seconds of each synthesized texture. We also created spectrally matched noises as in Experiment 2 and we used the same 20 catch trial stimuli from Experiments 1 and 2.

##### Procedure

The procedure was identical to that of Experiment 2.

##### Participants

A total of 46 participants were recruited through Prolific. Of these, 17 participants were excluded either because they failed the headphone check task, had self-reported hearing loss, withdrew from the experiment, or completed less than 90% of experimental trials. Finally, 1 participant was excluded due to low performance on catch trials (< 75% correct). This resulted in a total of 28 participants included in data analyses. Of these participants, 12 identified as female and 16 as male. The average age of participants was 33.8 (s.d. = 8.8). All participants were unique to this experiment.

##### Statistics and data analysis

The statistics and data analysis were identical to that of Experiment 2 apart from additionally performing an independent samples t-test to compare sensitivity across Experiments 2 and 3 and a repeated measures analysis of variance (ANOVA) to analyze the effect of source type on the number of sources reported.

#### Experiment 3 Results

With synthetic textures, participants were somewhat less accurate at distinguishing one from two sources than they were with recorded textures (d’=0.77 in Experiment 3 compared to d’=1.33 in Experiment 2, unpaired t-test t(51)=3.96, p<0.001, Cohen’s d=1.07), but were still much better than chance (Fig. 3D; higher proportion of two-source judgments for two-texture compared to one-texture scenes, paired-samples t-test t(27)=11.96, p<0.001, Cohen’s d=1.41, with sensitivity much better than chance, t(27)=11.98, p<0.001, Cohen’s d=2.20). The gap between recorded and synthetic textures could reflect statistical properties not captured by the texture model, or a role for other sound properties not well-described by time-averaged statistics (for instance, single instances of incidental sound features that might provide a cue to distinct sources).

Participants were also much more likely to report two sources for a mixture of synthetic textures than for a mixture of spectrally matched noises (repeated measures ANOVA, main effect of stimulus type F(1,27)=358.83, p<0.001, *η*^2^*_partial_* =0.93). This result suggests that higher-order statistical structure captured by the M&S texture model supports the perception of concurrent texture sources.

### Experiment 4: Multiple classes of higher-order statistics contribute to texture streaming

In Experiment 4, we manipulated the statistical properties defining the source textures to ask which components of the statistical representation captured by the M&S texture model contribute to the perceptual organization of concurrent textures. The full set of M&S texture statistics were measured from each of the recorded textures of Experiment 2 (see Table 2). Synthetic textures were then generated by matching different subsets of statistics, akin to experiments that have measured the effect of different classes of statistic on texture recognizability^21^.

#### Experiment 4 Methods

##### Stimuli

Stimuli were like those of Experiments 2 and 3, except that we used textures synthesized using different subsets of statistics. Specifically, we used the following 6 subsets of statistics: 1) cochlear filter power (P), 2) cochlear filter power and cochlear envelope marginals (P+M), 3) cochlear filter power, cochlear envelope marginals and cochlear envelope correlations (P+M+C), 4) cochlear filter power, cochlear envelope marginals and modulation power (P+M+MP), 5) cochlear filter power, cochlear envelope marginals, cochlear envelope correlations and modulation power (P+M+C+MP), 6) cochlear filter power, cochlear envelope marginals, cochlear envelope correlations, modulation power, and modulation correlations (P+M+C+MP+MC; full synthesis used in Experiment 3). Because the first condition (P) creates noise that is approximately spectrally matched to the texture from which cochlear filter power is measured, we did not also include separate spectrally matched noise stimuli as we did in Experiments 2 and 3. Otherwise, we created experimental stimuli in the same manner as Experiments 2 and 3 (i.e., using the same sets of source pairings) using the first four seconds of each synthesized texture. We also used the same 20 catch trial stimuli from Experiments 1-3.

##### Procedure

Each participant was randomly assigned one of the five sets of 60 source pairings, and heard 60 experimental scenes, one per pairing. The pairings were divided evenly among the six synthesis conditions (10 pairings per condition), and within each condition, half were rendered as two-source scenes and half as one-source scenes. Each participant therefore heard five one-source and five two-source scenes in every synthesis condition. Because every scene was built from a different pairing, no source was presented more than once in a session. Across participants, the assignment of pairings to the six synthesis conditions was rotated (6 rotations), and the assignment of pairings to one- versus two-source scenes was reversed (2 versions). This yielded 12 assignments (6 × 2) for each of the five pairing sets, or 60 in total, which were randomly assigned to participants. The experiment consisted of 80 trials (60 experimental trials and 20 catch trials), presented in a random order for each participant. Participants heard each trial once and judged the number of sources (one or two).

##### Participants

A total of 157 participants were recruited through Prolific. Of these, 56 participants were excluded either because they failed the headphone check task, had self-reported hearing loss, withdrew from the experiment, or completed less than 90% of experimental trials. No participants were excluded due to low performance on catch trials (< 75% correct). This resulted in a total of 101 participants included in data analyses. Of these participants, 32 identified as female, 67 as male, and 2 as nonbinary. The average age of participants was 32.7 (s.d. = 9.9). All participants were unique to this experiment.

##### Statistics and data analysis

We computed hit rates, false alarm rates, and d’ (as in previous experiments) separately for each synthesis condition. We performed a repeated measures analysis of variance (ANOVA) to analyze the effect of synthesis condition on sensitivity and the mean number of sources reported. We assumed data were normally distributed and evaluated this by eye. For each effect of interest, we reported the F-statistic, p-value and *η*^2^*_partial_*.

#### Experiment 4 Results

As shown in Fig. 3E, the inclusion of additional subsets of statistics improved the ability to distinguish one from two sources. This result held both for the objective measure of streaming provided by d’ (repeated measures ANOVA, main effect of synthesis condition: F(5,500)=7.47, p<0.001, *η*^2^*_partial_* =0.07) and for the average number of sources reported, across both one- and two-source trials (repeated measures ANOVA, main effect of synthesis condition: F(5,500)=112.73, p<0.001, *η*^2^*_partial_* =0.53). Together, the results of Experiments 2-4 establish that texture streaming depends crucially on the higher-order statistical properties that characterize natural sound textures.

### Experiment 5: Scene statistics contain sufficient information to support texture streaming

The preceding experiments showed that the statistical structure of the constituent textures influences streaming (Experiments 2-4). However, the statistics of the individual sources are not directly available to a listener. We therefore asked whether the statistical representation of the scene itself (i.e., the statistics a listener could in principle directly measure) contains sufficient information to distinguish scenes composed of one versus two sources. To answer this question, we performed a complementary experiment in which we synthesized scenes directly from their statistical representation (Experiment 5). Rather than synthesizing two source textures separately and summing their waveforms, as in Experiments 2-4, we instead generated two-source scenes by summing the waveforms of recorded textures, measuring the statistics of the resulting scene and then synthesizing a new sound matched to those scene statistics (Fig. 4A). If the information preserved by the scene statistics is sufficient to support this perceptual distinction between one and two sources, listeners should correctly distinguish the scenes generated from mixture statistics from those generated from the statistics of individual sources.

**Figure 4.**
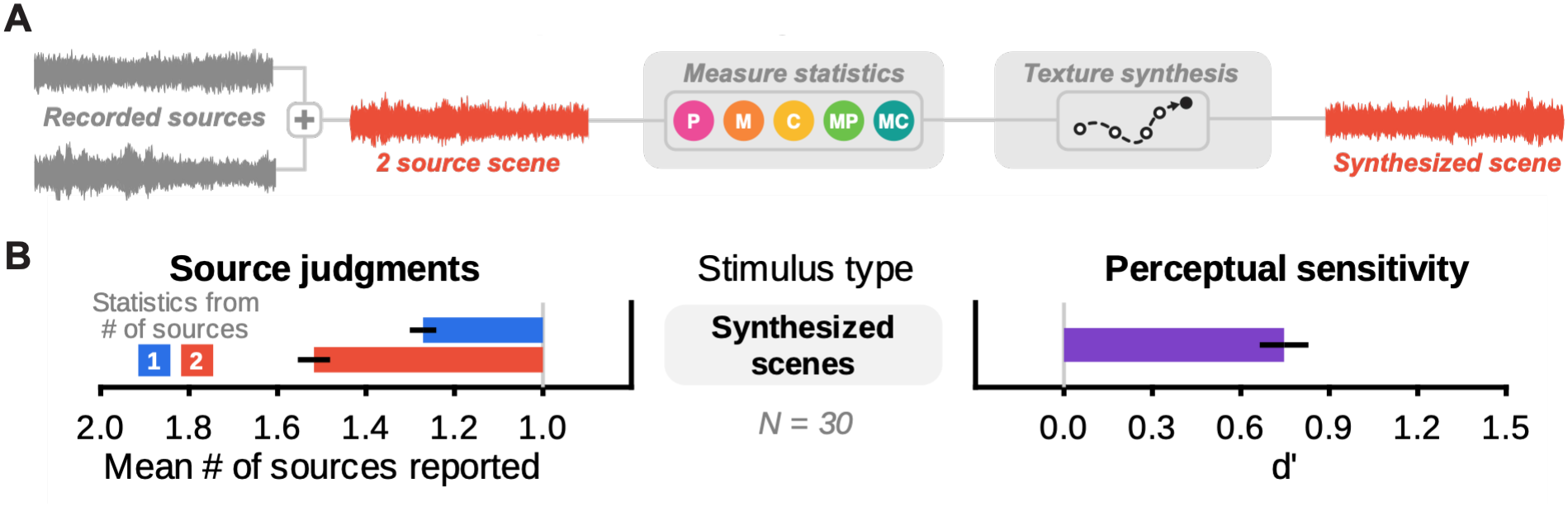
Experiment 5: Scene statistics support texture streaming. **A**. Stimulus generation. Statistics were measured from scenes and used to synthesize stimuli. **B**. Results of Experiment 5 (discrimination of one vs. two concurrent textures, with scenes synthesized from statistics). Left panel: mean number of sources reported for sounds generated from one-source or two-source scenes. Right panel: sensitivity to presence of two sources. Here and elsewhere, error bars plot SEM.

#### Experiment 5 Methods

##### Stimuli

We used the 300 source pairings from Experiments 2–4 (Table 4). For each pairing, we rendered a two-source scene by normalizing the two recorded textures to the same RMS level and summing their waveforms (as in Experiment 2). We then measured the full set of statistics from each two-source scene and synthesized a new sound matched to the scene statistics, using the synthesis procedure described above in Experiment 3. The two-source scenes in this experiment thus differed from those of Experiment 3 in that we synthesized sounds directly matched to the mixture statistics as opposed to synthesizing two source textures separately and summing their waveforms. One-source scenes used the same synthetic textures from Experiment 3. As in previous experiments, all stimuli were RMS-normalized to prevent sound level from being used as a cue to judge the number of sources. We again used the first four seconds of each synthesized texture as the stimulus. We additionally used the same 20 catch trials as in Experiments 1–4.

##### Procedure

Each participant was randomly assigned one of the five sets of source pairings (60 pairings). Half of the pairings were presented as two-source scenes and the other half as one-source scenes, with assignments counterbalanced across participants. The experiment consisted of 80 trials (60 experimental trials and 20 catch trials) in random order. Participants heard each trial once and judged the number of sources (one or two).

##### Participants

A total of 44 participants were recruited through Prolific. Of these, 14 participants were excluded either because they failed the headphone check task, had self-reported hearing loss, withdrew from the experiment, or completed less than 90% of experimental trials. No participants were excluded due to low performance on catch trials (< 75% correct). This resulted in a total of 30 participants included in data analyses. Of these participants, 12 identified as female, 18 as male. The average age of participants was 40.3 (s.d. = 12.9). All participants were unique to this experiment.

##### Statistics and data analysis

Hit rates, false alarm rates, and d’ were computed as in previous experiments. We compared the mean number of sources reported for one- and two-source scenes with a paired-sample t-test, and tested whether d’ differed from zero with a one-sample t-test. To compare with Experiment 3 (results using synthetic textures only), we used a mixed-design ANOVA on the mean number of sources reported (with experiment as the between-subjects factor), and unpaired t-tests on d’ and on the response criterion 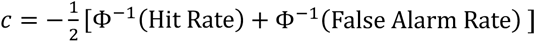.

#### Experiment 5 Results

As shown in Fig. 4B, listeners reliably distinguished scenes synthesized from the statistics of one- versus two-source scenes, making more two-source judgments for the latter (t(29)=8.46, p<0.001, Cohen’s d=1.31), with sensitivity substantially above chance (d′=0.75; t(29)=9.04, p<0.001, Cohen’s d=1.61). We note that the average number of sources reported was lower in Experiment 5 compared to Experiment 3, which also used synthetic textures (mixed-design ANOVA, main effect of experiment: F(1,56)=23.51, p<0.001, *η*^2^*_partial_* =0.30). This difference may reflect the inclusion of spectrally matched noise stimuli in Experiment 3 (but not Experiment 5). Because these noises evoke a strong percept of a single source, their inclusion may have biased participants toward reporting two sources more often for texture stimuli. Consistent with this explanation, the response criterion was more liberal in Experiment 3 than in Experiment 5 (c=−0.32 vs. 0.33; unpaired t-test t(56)=-4.75, p<0.001, Cohen’s d=-1.23). Nonetheless, sensitivity did not differ significantly between experiments (d′=0.77 in Experiment 3 vs. 0.75 in Experiment 5; unpaired t-test t(56)=0.24, p=0.81, Cohen’s d=0.06). Thus, synthesizing scenes directly from their statistical representation was sufficient to evoke a substantial percept of two sources, demonstrating that humans can use the information captured by this representation for texture streaming.

### Experiment 6: Texture streaming builds up over time

Previous work on the perception of individual textures suggests that their statistical properties are estimated over relatively long temporal windows on the order of seconds^25,43^. If texture streaming depends on estimating such statistics, then greater exposure to a scene should provide more reliable statistical estimates and, consequently, support more accurate perception of the number of sources. Based on classical work with synthetic stimulus sequences, exposure to a scene might also be expected to produce an increase in the tendency to hear two sources^4^, an effect classically referred to as “build up” of streaming. To probe for the presence of both these effects, we presented listeners with scenes of different durations and asked whether streaming judgments changed with duration (Experiment 6).

#### Experiment 6 Methods

##### Stimuli

We used the synthetic textures of Experiment 3 and varied duration by excerpting each texture (from its beginning) into 100, 200, 400, 800, 1600, and 3200 ms segments (the longest duration was thus slightly shorter than the duration used in the other streaming experiments). Because trials were blocked by duration, each duration block required its own catch trials. The 20 catch stimuli used in previous experiments could not be divided evenly across six durations, so we assigned them to the five longest durations (200–3200 ms), yielding four catch trials per duration (two one-source and two two-source), each excerpted to the duration of its block. For the 100 ms block, we added four catch trials (two speech alone and two speech plus texture) built from the existing speech catch stimuli. These assignments were fixed across participants; each participant heard 24 total catch trials.

##### Procedure

Each participant was assigned one of the five sets of source pairings and heard 60 experimental scenes, one per pairing. The pairings were divided evenly among the six durations (10 pairings per duration), and within each duration, half were rendered as two-source scenes and half as one-source scenes. Across participants, the assignment of pairings to durations was rotated (6 rotations), and the assignment of pairings to one- versus two-source scenes was reversed (2 versions). This yielded 12 assignments (6 × 2) for each of the five pairing sets, or 60 in total, which were randomly assigned to participants. The experiment also included 24 catch trials, divided evenly among the durations (two one-source and two two-source per duration), for a total of 84 trials. Trials were blocked by duration, with block order randomized across participants and trial order randomized within each block. Participants heard each trial once and judged the number of sources (one or two).

##### Participants

A total of 162 participants were recruited through Prolific. Of these, 63 participants were excluded either because they failed the headphone check task, had self-reported hearing loss, withdrew from the experiment, or completed less than 90% of experimental trials. Finally, 8 participants were excluded due to low performance on catch trials (< 75% correct). This resulted in a total of 91 participants included in data analyses. Of these participants, 36 identified as female, 52 as male, and 2 as nonbinary (1 participant did not provide a response). The average age of participants was 38.1 (s.d. = 12.3). All participants were unique to this experiment.

##### Statistics and data analysis

The statistics and data analysis were identical to that of Experiment 4 but with source duration as the factor. We additionally compared sensitivity at 800 and 3200 ms with a paired-samples t-test. When Mauchly’s test indicated that the assumption of sphericity had been violated, the Greenhouse-Geisser correction was applied to adjust the degrees of freedom for the corresponding tests.

#### Experiment 6 Results

At the shortest duration tested (100 ms), listeners could not distinguish between one- and two-source scenes (t(90)=-0.49, p=0.62, Cohen’s d=-0.05). Sensitivity improved at longer durations (repeated measures ANOVA on d’, main effect of stimulus duration F(5,450)=10.92, p<0.001, *η*^2^*_partial_* =0.11), consistent with discrimination being supported by statistics that must be integrated over time.

However, as stimulus duration increased, listeners also tended to report more sources on average, both for one- and two-source scenes (Fig. 5; repeated measures ANOVA on average number of sources reported, main effect of stimulus duration F(4.32,388.86)=62.84, p<0.001, *η*^2^*_partial_* =0.41). As a result, sensitivity to one-vs-two sources peaked at 800 ms, and was in fact significantly worse at 3200 ms (t(90)=-2.18, p=0.03, Cohen’s d=-0.30). This result indicates that the perception of multiple streams tended to build up to some extent even for textures that we had considered to be a single source. This effect could be explained by the fact that some natural textures involve more than one type of underlying sound event despite originating from a coherent source in the world. For instance, the sound of fire contains both wind-like sound from air convection and crackles from the rapid release of pressure when pockets of moisture vaporize. With sufficient exposure to a texture, listeners may distinguish these components of individual texture recordings, producing an increase in the number of sources they report, akin to what happens when people listen to sequences of tones or other synthetic elements^4^.

**Figure 5.**
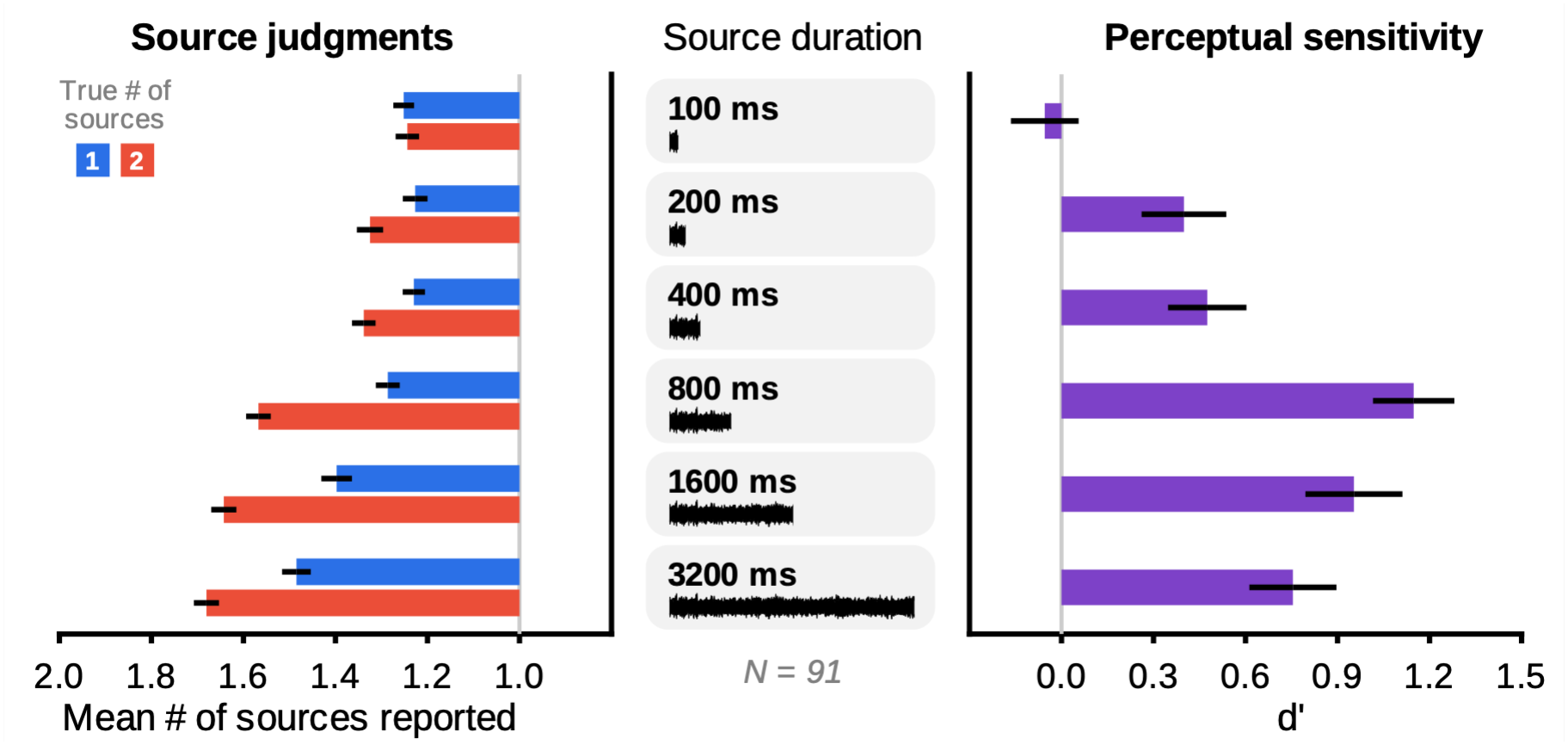
Experiment 6: Buildup of texture streaming. Results of Experiment 6. Listeners heard a sound signal that was either an excerpt of a single source texture (one-source scene) or a superposition of two source textures (two-source scene) and judged whether the sound contained one or two sources. Texture excerpts varied in duration across trials. Left panel: average number of sources reported for sound generated from one and two texture sources as a function of duration. Right panel: sensitivity to presence of two sources. Error bars plot SEM.

Overall, the increase in streaming with duration is consistent with an account in which listeners accumulate statistical evidence about the auditory scene over time. This result is reminiscent of classic effects of buildup of auditory streaming, in which the perceptual organization of sequences of tones changes over time^4^. Our results indicate that analogous effects occur for textures, potentially explained by statistical evidence accumulating over time.

### Experiments 7 and 8: Similarity predicts, but does not fully explain, texture streaming

We next asked whether the relationship between the statistical properties of constituent sources influences the perceptual organization of a scene. In classical auditory streaming, one important determinant of perceptual organization is the similarity of the elements composing a scene (for instance, similarity in the frequency or timbre of tones)^3,40^. However, these studies generally involve experimental stimuli with discrete elements (e.g., tones) that can plausibly be individually detected, compared, and subsequently grouped into streams. Textures and most other real-world sounds differ from tone sequences in that the constituent elements are not necessarily individually detectable or memorable^22^, particularly when two textures are superimposed. It was thus unclear whether similarity might play an analogous role for textures and whether similarity in dimensions beyond the frequency spectrum might matter for texture streaming. We probed for such relationships using both objective metrics of distance in the space of statistics, and subjective judgments of similarity.

#### Sound texture distance metric

To quantify the similarity between texture sources with an objective measure, we developed a “texture distance” metric, which we subsequently used to investigate the relationship between similarity and streaming. Simply calculating the Euclidean distance using all texture statistics gave poor results, because different statistics are on different scales, and because classes of statistics with large numbers of statistics (e.g., 1,225 envelope correlations versus only 50 envelope means) tended to disproportionately dominate the distance. To circumvent this problem, we first put all statistics onto a common scale by z-scoring each statistic using its mean and standard deviation measured across a large reference set of natural textures drawn from AudioSet^44^ using a screening procedure developed in previous work^32,45^. Next, we divided each z-scored statistic by the square root of the number of statistics within its class to give each statistic class equal weight. We then computed the Euclidean distance between pairs of sources using these normalized statistics to obtain the “texture distance”.

To compare streaming judgments to this texture distance, for each two-source stimulus in an experiment, we pooled participants’ responses and calculated the mean number of sources reported. We then computed the texture distance between the constituent sources and performed a correlation analysis to assess the relationship between the streaming judgments and the log-transformed texture distances (which were more linearly related to the judgments than the raw distances). We repeated this analysis using texture distances computed separately from each class of statistics (see “Sound texture model”). We reported the Pearson correlation coefficients (r) and p-values. To account for measurement noise, we also report correlations corrected for attenuation. Because the texture distance is computed directly from the stimuli, it was treated as noiseless. The reliabilities of other measures (streaming judgments from Experiment 1 and Experiment 8 or similarity ratings from) were estimated by measuring the (Spearman-Brown corrected) split-half reliability.

#### Experiment 7: Similarity judgments with recorded textures

The purpose of Experiment 7 was to obtain similarity judgments for pairs of textures, to enable comparison of streaming judgments to the subjective similarity of the underlying sources.

#### Experiment 7 Methods

##### Stimuli

We used the same 30 texture source pairings from Experiment 1, but this time used 3-second-long excerpts to reduce the overall duration of a trial given that the sources were played sequentially rather than concurrently as in the streaming experiments. Each stimulus consisted of the two texture sources from a pair, played sequentially with a 0.5-second silent gap in between. The order of the texture sources within each pair was randomized across participants to eliminate order effects. We also created a set of catch trials using the same texture and speech excerpts from Experiment 1. Specifically, we used 10 “very similar” catch trials each using two distinct excerpts from the same texture recording, and 10 “not at all similar” catch trials each using one speech excerpt and one texture excerpt.

<u>Procedure</u>: The experiment consisted of 50 trials (30 experimental trials and 20 catch trials) presented in a random order for each participant. Participants listened to each stimulus as many times as needed and rated the similarity between each pair of sounds using a 10-point scale, where 1 was “not at all similar” and 10 was “very similar”.

##### Participants

A total of 120 participants were recruited through Amazon Mechanical Turk. Of these, 67 participants were excluded either because they failed the headphone check task, had self-reported hearing loss, withdrew from the experiment, or completed less than 90% of experimental trials. Finally, 14 participants were excluded due to low performance on catch trials (see “<u>Statistics</u> <u>and data analysis</u>” below). This resulted in a total of 39 participants included in data analyses. Of these participants, 15 identified as female and 19 as male (5 participants did not provide a response). The average age of participants was 37.6 (s.d. = 9.9). All participants were unique to this experiment.

##### Statistics and data analysis

We considered “very similar” catch trials as correct if participants responded with a rating of 9 or higher and considered “not at all similar” catch trials as correct if participants responded with a rating of 2 or lower. We used these criteria to evaluate participants’ performance on the catch trials and excluded any participant whose performance was less than 75% correct. Next, for each stimulus (texture pair), we calculated the mean similarity rating across participants. We then performed a correlation analysis to assess the relationship between the similarity ratings and the streaming judgments of Experiment 1. We reported the Pearson correlation coefficient (r) and p-value. Finally, a split-half reliability analysis was performed using the same procedure described in Experiment 1. We reported the mean split-half reliability of the similarity ratings and the empirical 95% confidence interval surrounding the mean.

#### Experiment 8: Large-scale measurement of streaming judgments of synthetic textures

The purpose of Experiment 8 was to obtain reliable estimates of streaming judgments for a large set of stimuli, in order to compare streaming judgments to the objective statistical similarity of the underlying sources.

#### Experiment 8 Methods

##### Stimuli

We used the synthetic textures from Experiment 3 (omitting the spectrally matched noises) and the 300 source pairings of Experiments 2–6.

##### Procedure

Each participant was assigned one of the five sets of source pairings and heard 80 trials (60 experimental, 20 catch) in random order, with equal numbers of one- and two-source trials. Participants heard each trial once and judged the number of sources (one or two).

##### Participants

A total of 612 participants were recruited through Prolific. Of these, 226 participants were excluded either because they failed the headphone check task, had self-reported hearing loss, withdrew from the experiment, or completed less than 90% of experimental trials. Finally, 1 participant was excluded due to low performance on catch trials (< 75% correct). This resulted in a total of 385 participants included in data analyses. Of these participants, 185 identified as female, 196 as male, and 2 as nonbinary (2 participants did not provide a response). The average age of participants was 39.6 (s.d. = 12.2). All participants were unique to this experiment.

##### Statistics and data analysis

Hit rates, false alarm rates, and d’ were computed as in previous experiments. As in Experiments 1 and 3, we compared the mean number of sources reported for one- and two-source scenes with a paired-samples t-test and tested whether d’ differed from zero with a one-sample t-test. Reliability of the mean judgments for each stimulus was estimated with the split-half procedure described in Experiment 1, with one modification. Because participants in Experiment 8 heard different subsets of the stimuli, we split the pooled responses to each stimulus, rather than the participants, into random halves for measuring split-half reliability. We correlated the mean judgment for each two-source scene with the log-transformed texture distance between its constituent sources (repeating for each statistic class and correcting for attenuation).

#### Experiment 7 and 8 Results

We first measured the distance between textures in the texture statistic space (Fig. 6A) and asked whether this could predict if human listeners report hearing one or two sources for two-source scenes. As shown in Fig. 6B, scenes with more objectively dissimilar textures were more likely to be heard as two sources (r=0.51, p=0.004; r=0.52 corrected for attenuation). A similar relationship obtained using subjective similarity ratings (Fig. 6C-D, r=-0.58, p<0.001; r=-0.60 corrected for attenuation; split-half reliability of similarity ratings r=0.97, 95% CI: [0.95, 0.98]). Texture distance was correlated with similarity ratings (r=-0.72, p<0.001; r=-0.73 corrected for attenuation), and partial correlations with streaming judgments were much lower than the raw correlations and no longer statistically significant (controlling for distance, the correlation between streaming and similarity was r=-0.36, p=0.06, r=-0.38 corrected for attenuation; controlling for similarity, the correlation between distance and streaming was r=0.17, p=0.39, r=0.15 corrected for attenuation), confirming the expectation that texture distance captures aspects of similarity.

**Figure 6.**
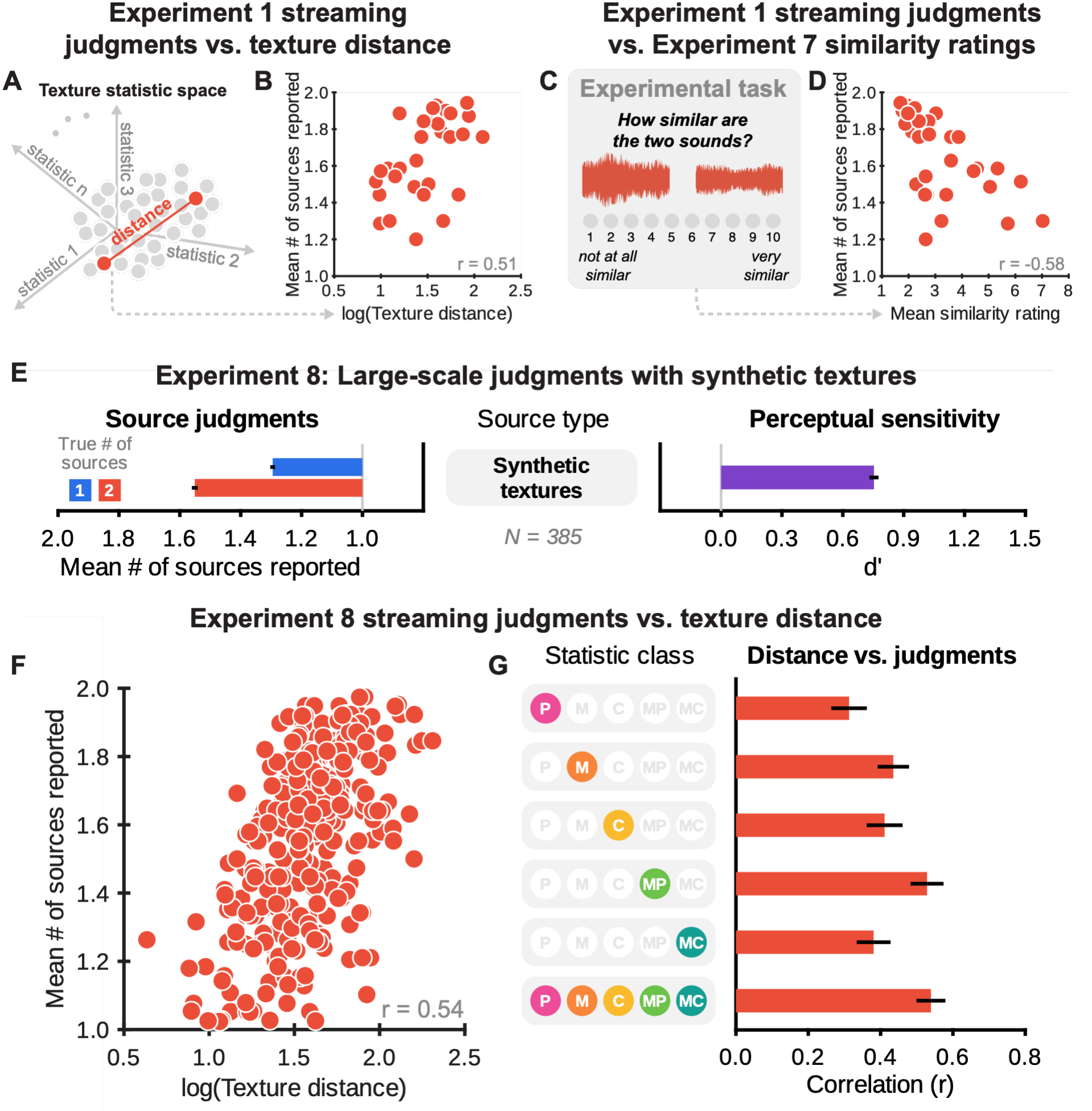
Experiments 7 and 8: Detection of concurrent textures is correlated with texture similarity. **A.** Measurement of distance between pairs of texture sources in the space of texture statistics. **B.** Mean number of sources reported from Experiment 1 plotted vs. distance between pairs of texture sources in space of statistics. **C**. Experiment 7 task. Listeners heard a pair of source textures, presented sequentially, and rated their similarity. **D**. Mean number of sources reported from Experiment 1 plotted vs. mean similarity between texture sources from Experiment 7. **E**. Results of Experiment 8 (same task as Experiment 1, but with the 300 two-source scenes from previous experiments, and a larger sample size to obtain reliable results for individual mixtures). **F**. Mean number of sources reported from Experiment 8 plotted vs. distance between pairs of texture sources in space of statistics. **G**. Correlation between mean number of sources reported from Experiment 8 and texture distance computed with different classes of statistics. Error bars denote one standard error of the correlation bootstrapped over stimuli.

We next asked whether this relationship generalized across the larger (N=300) set of texture mixtures used in Experiments 2-6. To obtain reliable estimates of streaming judgments for these stimuli, we ran an additional experiment (Experiment 8) with a large participant sample (yielding highly reliable mean judgments for individual stimuli: r=0.92, 95% CI: [0.91, 0.93]) that replicated the results with synthetic texture sources from Experiment 3 (Fig. 6E; d′=0.77 in Experiment 3 vs. 0.75 in Experiment 8; unpaired t-test t(411)=0.22, p=0.83, Cohen’s d=0.04). The distance between the constituent textures again was somewhat predictive of human judgments (Fig. 6F, r=0.54, p<0.001; r=0.56 corrected for attenuation), but again did not entirely explain them, replicating the relationship across a much larger stimulus set.

We also asked whether the streaming-similarity relationship was stronger for some statistical properties than others. All statistic classes showed some streaming-similarity relationship (r=0.31 to 0.53, all p<0.001, Fig. 6G and Table 5). The role of statistics related to correlations and temporal modulations is intuitively consistent with previous proposals that streaming should be influenced by correlated modulations^46^. Overall, though, the relationship between similarity and streaming was not specific to any one class of statistic.

**Table 5.** Correlations between the log texture distance for each statistic class and the mean number of sources reported for the 300 two-source scenes in Experiment 8. Corrected values are corrected for attenuation using the split-half reliability of the judgments. All uncorrected correlations were significant (*p* < 0.001).

| **Statistic class** | ***r*** | ***r* (corrected)** |
|---|---|---|
| Subband power (P) | 0.31 | 0.33 |
| Envelope marginals (M) | 0.44 | 0.45 |
| Envelope correlations (C) | 0.41 | 0.43 |
| Modulation power (MP) | 0.53 | 0.55 |
| Modulation correlations (MC) | 0.38 | 0.40 |
| All statistics | 0.54 | 0.56 |

These results reveal that similarity of statistical properties of the sources composing an auditory scene predicts the perceptual organization of the resulting scene, analogous to the role of similarity in classical streaming with tone sequences but applied to the higher-order statistics that define natural textures. Thus, some of the systematic errors evident in Fig. 1C and Fig. 6 can be understood as the result of the constituent textures having similar statistics and potentially being mistaken for a single texture as a result. However, neither similarity measure explained all of the reliable variance in human judgments. We also note that source similarity does not itself provide an explanation of texture streaming given that a listener does not have direct access to the statistics of the constituent sources. Nonetheless, its influence on perceptual organization is an effect that accounts of auditory scene analysis must explain.

## Discussion

We investigated the perception of auditory scenes composed of sound textures. We found that human listeners were able to determine whether a scene contained one or two textures much better than chance, and that this ability depended critically on the higher-order statistical structure of the source textures. Multiple higher-order statistical properties (envelope marginal statistics, envelope correlations, and modulation statistics) contributed to the effect. The ability to discriminate the number of sources increased with duration up to about a second, consistent with the need to accumulate evidence of texture statistics. However, the tendency to hear single textures as two sources also increased with duration. This may reflect the fact that many textures contain components that could plausibly arise from distinct sources (e.g., the roar and crackle of fire), with evidence for such components also accumulating over time. Analogous to classical streaming effects with synthetic stimuli, the tendency to perceive a mixture as two sources was partially predicted by the similarity of the source textures. The results indicate that humans have internalized knowledge of the statistical properties of individual textures and their mixtures and use this knowledge to analyze real-world auditory scenes.

### Relation to prior work

Prior work on the perceptual organization of extended sound sources (“streaming”) has mostly focused on simple synthetic stimuli composed of discrete elements. Two main results from this body of work involve the role of similarity in grouping of elements^17^, and the buildup of streaming over time^4^. We found that both effects are also present for realistic sound textures. However, the problem of separating concurrent textures differs from classical streaming demonstrations in an important respect. For classically studied synthetic sound sequences composed of discrete elements, similarity can plausibly be evaluated from the stimulus, because the elements are well separated in the time-frequency decomposition of the cochlea and can, in principle, be individually detected from the stimulus. It is thus tempting to explain classical results intuitively in terms of an inference about the grouping of the underlying elements, with sufficiently similar elements being interpreted as one source, and elements that cluster into internally similar but mutually dissimilar groups interpreted as different sources. By contrast, similarity does not provide a clear explanation of how textures are streamed. Because the constituent textures in a scene tend to overlap on the cochlea, it is not clear that a listener can directly measure their statistics (and thus their similarity) from the stimulus. The effect of similarity therefore does not, on its own, provide an explanation of texture streaming despite being predictive of streaming given knowledge of the constituent textures. It remains possible that texture sources cluster in some other (higher-order) feature representation used by the brain, but that remains to be demonstrated.

Another contribution of the present work is to quantitatively evaluate the extent to which similarity can predict streaming. Because textures are rich and varied, we were able to generate large numbers of different texture mixtures, and with the aid of online experiments, we obtained highly reliable mean judgments of the number of perceived sources. Because these judgments vary substantially across mixtures, this experimental data provides a stronger test of the role of similarity in streaming than was previously possible. Our results show that similarity (measured both objectively and subjectively) is correlated with streaming judgments, but accounts for only a modest fraction of the explainable variance. Overall, the results indicate that the similarity effect is something a theory of streaming must account for, but on its own does not explain streaming.

Our experiments build on a growing body of work characterizing the acoustics and perception of sound textures. The recognition and discrimination of textures is thought to be mediated by estimates of statistics accumulated over time^22–25,27^. The increase in streaming with stimulus duration is broadly consistent with previous estimates of the timescale of statistical estimation^25,43^ and the idea that texture streaming depends, in some way, on an inference involving statistics.

Different statistical properties appear to be estimated over different timescales^32,43^ (perhaps because they require different amounts of acoustic evidence for reliable estimation), raising the possibility that the temporal dynamics of texture streaming could reflect the accumulation of multiple statistical cues operating over different timescales.

Previous work also provided some evidence that texture perception interacts with auditory scene analysis, finding that estimates of a texture’s statistics tend to exclude brief concurrent sounds^25^, and that estimation of a texture’s statistical properties aids the detection of concurrent sounds^32^. One prior study also provided some initial evidence for texture streaming, showing that textures can be perceptually filled in during interrupting sounds that mask the texture^31^, thus demonstrating that a texture can be represented concurrently with another sound source. The present results show that streaming can occur for concurrent textures even in the absence of other cues, such as onset or level differences, that typically support the perception of distinct sources. Such cues are common in real-world auditory scenes and likely contribute to texture streaming in meaningful ways that will be important to assess in future studies.

### Limitations

Our work relied on recordings of individual textures, which we informally screened to select sounds that seemed to arise from a homogeneous source in the world. The fact that human listeners could readily distinguish these recordings from their mixtures lends support to the idea that this screening was reasonably effective in identifying sounds resembling single sources. However, we acknowledge that our screening is imperfect, in part because the single-source criterion is inherently difficult to specify with precision. In particular, many textures that one might regard as having a single, well-defined source in the world nonetheless have hierarchical structure that can legitimately be viewed as involving more than one source. For instance, the sound of fire tends to involve wind-like sounds along with crackles and pops. Additional heterogeneity is also inevitably introduced by the necessity of recording many real-world sound textures in uncontrolled conditions. For example, a recording of rain may capture the sound of raindrops impacting the leaves of a tree along with the surface of a road, which may make distinctive sounds. Thus, the distinction into one or two sources is impoverished relative to both the generative process in the world and the richness of human perceptual interpretations. Even so, this simplified task offers a well-defined, objective way to begin characterizing the phenomenon of streaming with real-world sounds.

Experiments with natural sounds impose challenges that are largely absent in traditional experiments with simple synthetic stimuli. One challenge lies in characterizing the stimulus. Our analysis leveraged the fact that textures are well characterized compared to other classes of natural sounds, with standard models that capture known statistical properties^21^. However, we lack a well validated measure of perceptual similarity based on such models. Instead, we relied on a Euclidean distance metric that correlated with human similarity judgments but did not fully account for them. This shortcoming could reflect the omission of perceptually relevant statistical properties from the texture model, or the weighting of some statistics more than others by human listeners. A perceptual metric based on human judgments^47^ might fare better.

Our experiments establish that the information captured by texture statistics is sufficient to enable streaming, but do not reveal the mechanism by which listeners use these statistics to make streaming judgments. Our main contributions are to show that listeners can detect the presence of multiple concurrent textures and to identify constraints on this ability that future models must account for. Our work also leaves open what listeners perceive when they report hearing two texture sources. In particular, the extent to which listeners can accurately estimate the statistics of the underlying texture sources remains unclear.

In principle, texture streaming could be supported by knowledge of specific individual textures, akin to the “schemas” of words and melodies that contribute to the streaming of speech and music^1,33,48,49^. Alternatively, streaming could be mostly reliant on a prior over the relatively continuous space of texture statistical properties. The present experiments do not distinguish these two possibilities. The experiments also do not speak to the origins of the internalized knowledge of natural sound statistics that underlie texture streaming. It seems plausible that humans acquire this knowledge from a lifetime of auditory experience, but in principle such knowledge could be built into the auditory system via evolution.

We also did not explore the role of semantic congruity. Textures in the world tend to co-occur in particular combinations. For instance, the sound of a stream and of a flock of birds might be more likely to co-occur than the sound of a stream and a jackhammer. Such relationships plausibly influence recognition^50^, and could also influence the tendency to perceive a mixture as containing multiple sources in the world.

A role for schemas and semantic congruity might be evident in the contrast between the results of Experiments 2 and 3. These experiments revealed that streaming judgments were somewhat less accurate for synthetic textures, with the main difference being that one-source scenes were more likely to be judged to contain two sources when they were synthesized compared to when they were a recording of a texture. One explanation could be that imperfections in synthesis (due to the set of modeled statistical properties being incomplete) cause the synthetic textures to be somewhat less recognizable than the recorded textures. As a result, acoustically distinct sound components (e.g., the wind and crackles of fire) might be more likely to be judged as two different sources. By contrast, when heard in a recorded texture, listeners might be more likely to correctly recognize these sounds as due to a common source in the world. Such influences could reflect knowledge of specific textures that we encounter in the world (i.e., a schema).

One of the signature features of streaming with discrete elements is bistability. Some sequences of tones or speech sounds can alternate between being heard as one or two streams^16,49,51^. Because our stimuli were all relatively short (four seconds or less), we did not explore bistability, and it is not clear whether this aspect of classical streaming also applies to the streaming of textures.

There is also evidence that streaming is, in some cases, influenced by directed attention to one of several sound sources^52^. We did not manipulate attention in our experiments, but it is possible that judgments of two sources are made by “scanning” the scene by iteratively directing attention to different perceptual streams. Such behavior could provide an alternative explanation for the effect of duration seen in Experiment 6 (in that the process of scanning likely takes time).

Lastly, our experiments were restricted to mixtures of two textures. We made this choice as the one-vs-two judgments it enabled were analogous to those used in many classical studies of streaming. However, it is common for real-world auditory scenes to contain more than two texture sources, and it is possible that larger mixtures might reveal other effects. For instance, in other contexts human listeners have been found to underestimate the number of sources, for reasons that remain incompletely understood^53–55^.

### Future directions

Our experiments provide a wealth of data with which to develop and test future models of auditory scene analysis. Historically, models in this area have not been stimulus-computable (because they operate on abstracted symbolic input rather than actual audio signals), and so cannot be tested on realistic sounds^56,57^. While stimulus-computable models have begun to appear, they tend to explain only a few isolated phenomena^46,58^. At the other extreme, machine learning models trained to perform source separation of natural sounds^59–63^ tend, at present, to be brittle and do not account for classical perceptual phenomena with simple stimuli^64^.

Generative models offer a potential path forward, holding promise for explaining classical scene analysis phenomena while also accounting for the perception of everyday auditory scenes. Such models describe how auditory scenes are generated from individual sources. Given an observed scene, they can instantiate candidate scene explanations and score their probability. Perception can then be viewed as inferring the most probable explanation of an observed scene via a rapid search through candidate explanations. The most relevant existing generative model (that of Cusimano et al.^64^) accounts for many classical scene analysis phenomena and can be applied to everyday auditory scenes. However, for reasons of computational tractability, the model makes simplifying assumptions about the generative structure of natural sounds. Consequently, this model can only represent the spectrum of a texture and is insufficient to account for the effects studied in this paper. Accounting for texture streaming will require a new generation of models whose source representations reflect the rich, higher-order structure present in natural textures.

A generative model of how textures combine to form mixtures could potentially account for the results documented here. For instance, the effects of source similarity can likely be understood in terms of inference over latent sources. Specifically, similar sources may tend to generate mixtures whose statistics resemble those of a plausible single texture, causing a one-source explanation to be most likely. By contrast, dissimilar sources might generate mixtures whose statistics are difficult to explain as a single texture, leading to a two-source explanation. Under this view, the classical similarity principle might not necessarily reflect a grouping mechanism operating on discrete elements but instead could be a consequence of inference over latent sources.

## Acknowledgments

The authors thank Alex Durango and Jenelle Feather for porting the texture analysis and synthesis code to PyTorch, and Maddie Cusimano, Jenelle Feather, and Richard McWalter for helpful discussions in early stages of the project. This work was supported by NSF grant BCS-2240406 and an NSF Graduate Research Fellowship to J.M.H.

## Notes

### Competing Interest Statement

The authors have declared no competing interest.

